# Attribution granularity and the fidelity of model explanations for physiological waveforms

**DOI:** 10.64898/2026.12.06.771815

**Authors:** Chao Chen, Xinxin Li, Hongmiin Luo

**Affiliations:** School of Information Technology, Guangdong Industry Polytechnic University, Guangzhou 510300, China; School of Medicine and Health, Shunde Polytechnic University, Foshan 528300, China; Guangzhou University of Chinese Medicine, Guangzhou 510006, China

## Abstract

Attribution maps for waveform models are computed over units, such as windows or tokens, chosen before training and rarely reported. We make the unit the experimental variable. On a benchmark with known generative factors and computable exact Shapley values, varying only the partition shows fidelity follows alignment, not resolution. Aligned units reach 0.943, equal windows fall from 0.878 to 0.595, and at sixteen windows the correlation between a model’s accuracy and its fidelity collapses from 0.98 to 0.12. Moving boundaries at fixed unit count changes fidelity by 0.070, 94% of it from effective-unit count. A label-free manifold criterion scores which unit matters most, not the full profile, and standard faithfulness criteria disagree on identical partitions by a setting-dependent amount. The most common sanity check stays saturated everywhere we looked, including a 57-subject human cohort. We list five numbers any faithful-explanation claim should report.

---

An attribution map is what a clinician is shown when a prediction has to be justified. In a monitoring application the display is familiar, an arterial pressure tracing, a colour strip beneath it, two or three segments the model is said to have used. The strip carries a claim in causal form, that the model looked here, and it is read in that form by the person deciding whether to trust the number above it. The strip is not produced by the model but by an attribution method handed a division of the tracing into units, and that division, not the model, fixes the smallest region the strip can distinguish.

Write the division as a partition P of the input into K units. Every attribution method in use returns a vector indexed by units and constant inside each unit. The instances are Shapley values over a coalition set,^1,2^ integrated gradients along a path between units,^3^ occlusion by removing units,^4^ DeepLIFT by propagating activation differences unit by unit,^5^ local surrogates over unit perturbations,^6^ SmoothGrad over perturbed copies,^7^ and the Owen value between unions and within them.^8^ In each case the partition is an argument to the method, not a product of it. The map is then a step function whose step positions are the boundaries of P, so a window length, or a segmentation inherited from a plotting library, decides before training both the resolution of the explanation and the geometry of the features it names.

The finest available partition is not the remedy. Fidelity to the model does not improve as units get smaller. A unit below the scale of the structure the model reads holds fragments of it, and a Shapley mixture assembled from such units is a waveform no model saw in training. Nor is the partition an innocuous display choice. Two reports, “it uses the first third” and “it uses segments 2 and 5”, can each be correct about a partition, and a reader cannot tell which the model’s behaviour supports. Where a boundary falls inside a structure a clinician must interpret, the highlighted region moves for reasons unrelated to the model. The map is the artefact a clinician is shown,^9,10^ and reporting guidance for clinical prediction models covers whether a prediction is explained^11^ but not the resolution at which the explanation was computed. The partition is a measurement setting, reported less often than the metric from it.

The evaluation literature supplies the instruments, after the target was settled. Faithfulness is agreement with what the model computes, not plausibility to a reader.^12^ Deletion and insertion curves,^13^ the area over the perturbation curve,^14^ remove-and-retrain,^15^ keep-and-retrain,^16^ infidelity^17^ and benchmarks built on human rationales^18^ each score an explanation against a perturbation experiment. Aggregation over perturbation orders^19^ and relative rather than absolute ground truth^20^ refine the scoring, and sanity checks^21^ with a later audit of their reliability^22^ ask a prior question, whether a method passes at all. The shared design holds the data and the partition fixed, varies the explanation method, and scores. What the partition does to the score is neither measured nor reported.

A separate line of work inverts the question and treats the unit as the object to be found, learning sparse dictionaries whose features are then explained.^23,24^ We take a unit set as given and ask how much a statement about it can bear. Deletion leaves the data manifold,^15,25^ which motivated manifold-constrained attributions,^26^ generative replacement^27^ and amortised estimators.^28^ We use manifold distance in the opposite direction, as a criterion that scores a partition without labels. Variable-importance measures defined over a population of models^29^ shift the target from one model to many but keep the fixed-unit assumption. Outside machine learning a measurement is reported with its reliability.^30^ Inside faithfulness comparisons this is rare, and two criteria that disagree cannot both be calibrated against a noisy target.

Here we make the partition the experimental variable. We build a benchmark in which the generative factors of a waveform are known, so exact Shapley values are computable for the true function and for any model, and “faithful” carries a number. On that benchmark we vary nothing but the partition, holding the data, the models and the estimator fixed, then test on four simulated arterial sites, n = 3,833 each, where only criteria that need no ground truth apply. Five questions organise the analysis. Do finer units improve fidelity? Does boundary placement matter at a fixed unit count? Can a criterion score a partition without labels? Does attribution direction survive a controlled intervention? Do the criteria already in use agree with one another?

Fidelity does not follow resolution. Aligned units reach 0.943 and equal windows fall from 0.878 to 0.595, the last step (0.204) exceeding the three before it combined (0.144). As it falls, the rank correlation between fidelity and accuracy collapses from 0.984 to 0.119, so at sixteen windows the criterion stops separating better models from worse ones. Moving boundaries at a fixed count of eight changes fidelity by 0.070 (Fig. 1), of which 0.066 is attributable to effective units and 0.004 (95% CI [−0.014, +0.017]) to position. A label-free manifold criterion scores which unit matters most but not the full profile. Deletion AUC and keep-and-retrain correlate at −0.64 although both are defined so that higher is better, and randomization rejects nothing on any dataset we tried. The disagreement is not constant. Inside one dataset, flipping one preprocessing flag moves the correlation from −0.179 to −0.606. Five numbers follow.

**Fig 1.**
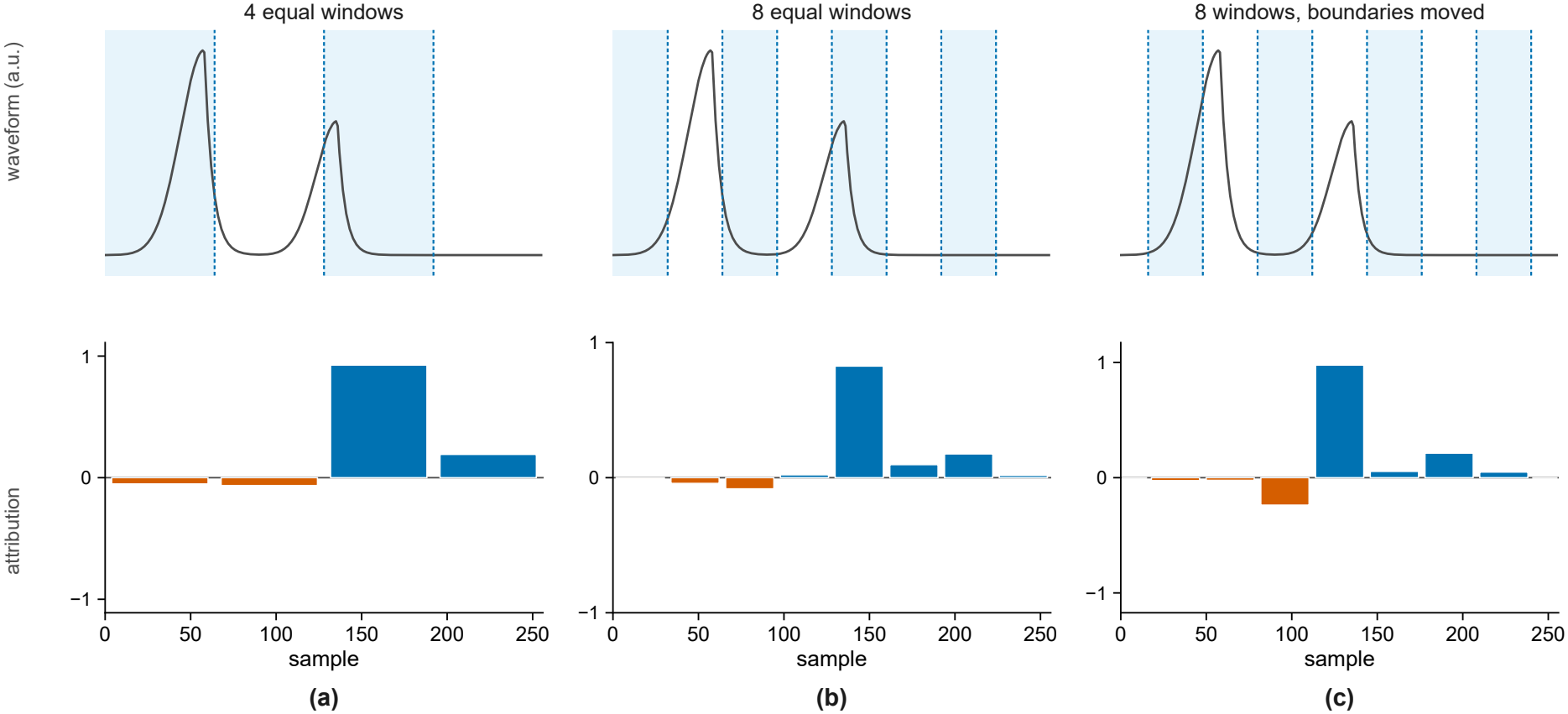
The partition fixes what the map can say. One waveform from the benchmark generator under three partitions. (a) Four equal windows. (b) Eight equal windows. (c) Eight equal windows with every boundary moved by half a window, the first and last segment being the two halves of one wrapped unit. Top, the waveform and the unit boundaries, with alternating units shaded. Bottom, the exact Shapley value of each unit, constant inside a unit by construction. The highlighted region moves between (b) and (c) although the unit count and the model are unchanged.

## Results

### Fidelity follows alignment, not resolution

If the partition were a resolution knob, fidelity would rise as units get finer and approach the aligned value in the limit. It does neither.

Across four mechanism families and three model classes, mean fidelity falls monotonically from 0.943 for the three aligned units to 0.595 for sixteen windows (Table 1), and the last step alone (0.204) exceeds the three preceding steps combined (0.144). The arithmetic sits in the generator. The width parameter spans 11.5 to 19.2 samples, so a 16-sample window is narrower than a single lobe and holds fragments of structure rather than structure (Methods).

**Table 1.** Mean fidelity and top-1 agreement by partition. Fidelity is the correlation between the model’s exact Shapley values and the true values, computed per mechanism family and model class.

| unit | ridge | GBM | MLP | mean fidelity | mean top-1 | mixture agreement |
|---|---|---|---|---|---|---|
| causal3 | 0.870 | 0.999 | 0.961 | 0.943 | 0.898 | 0.931 |
| K=2 | 0.840 | 0.899 | 0.896 | 0.878 | 0.784 | 0.922 |
| K=4 | 0.768 | 0.894 | 0.871 | 0.844 | 0.694 | 0.911 |
| K=8 | 0.751 | 0.828 | 0.818 | 0.799 | 0.520 | 0.888 |
| K=16 | 0.551 | 0.614 | 0.620 | 0.595 | 0.368 | 0.786 |

Neither unit count nor estimator accounts for it. K = 2 uses fewer units than the three causal factors and loses 0.065. K = 16 uses sixteen and loses 0.348. At K ≤ 8 sampled Shapley values agree with exact enumeration at rank correlation 0.993 to 1.000, and fidelity differs by at most 0.028.

The distributional view corrects one simplification (Table 2). The spread between model classes narrows in the middle of the ladder (0.130 at the aligned partition, 0.079 at K = 8) and re-opens at K = 16 (0.146). At that scale models do not converge on the same wrong answer, they fail in different directions, and the ordering of two classes reverses in one of four families.

**Table 2.** Distribution of fidelity across the ladder. Spread between model classes and mean manifold distance at each partition.

| unit | mean | s.d. | min | max | spread across models | manifold distance |
|---|---|---|---|---|---|---|
| causal3 | 0.943 | 0.094 | 0.667 | 1.000 | 0.130 | 0.000 |
| K=2 | 0.878 | 0.041 | 0.821 | 0.946 | 0.082 | 0.245 |
| K=4 | 0.844 | 0.072 | 0.690 | 0.943 | 0.136 | 0.249 |
| K=8 | 0.799 | 0.066 | 0.663 | 0.911 | 0.079 | 0.273 |
| K=16 | 0.595 | 0.110 | 0.292 | 0.724 | 0.146 | 0.321 |

What decreases monotonically is the partition’s usefulness for comparing models. The rank correlation between fidelity and accuracy is 0.984 at the aligned partition and falls to 0.511, 0.513 and 0.540 at K = 2, 4 and 8, then to 0.119 at K = 16, the finest grid (means over three seeds, Fig. 2b). When units are aligned, “is this model faithful?” is nearly the same question as “is this model accurate?”. At fine windows the two decouple. The last rung is not resolved, its rank correlation ranging from −0.098 to +0.238 across seeds.

**Fig 2.**
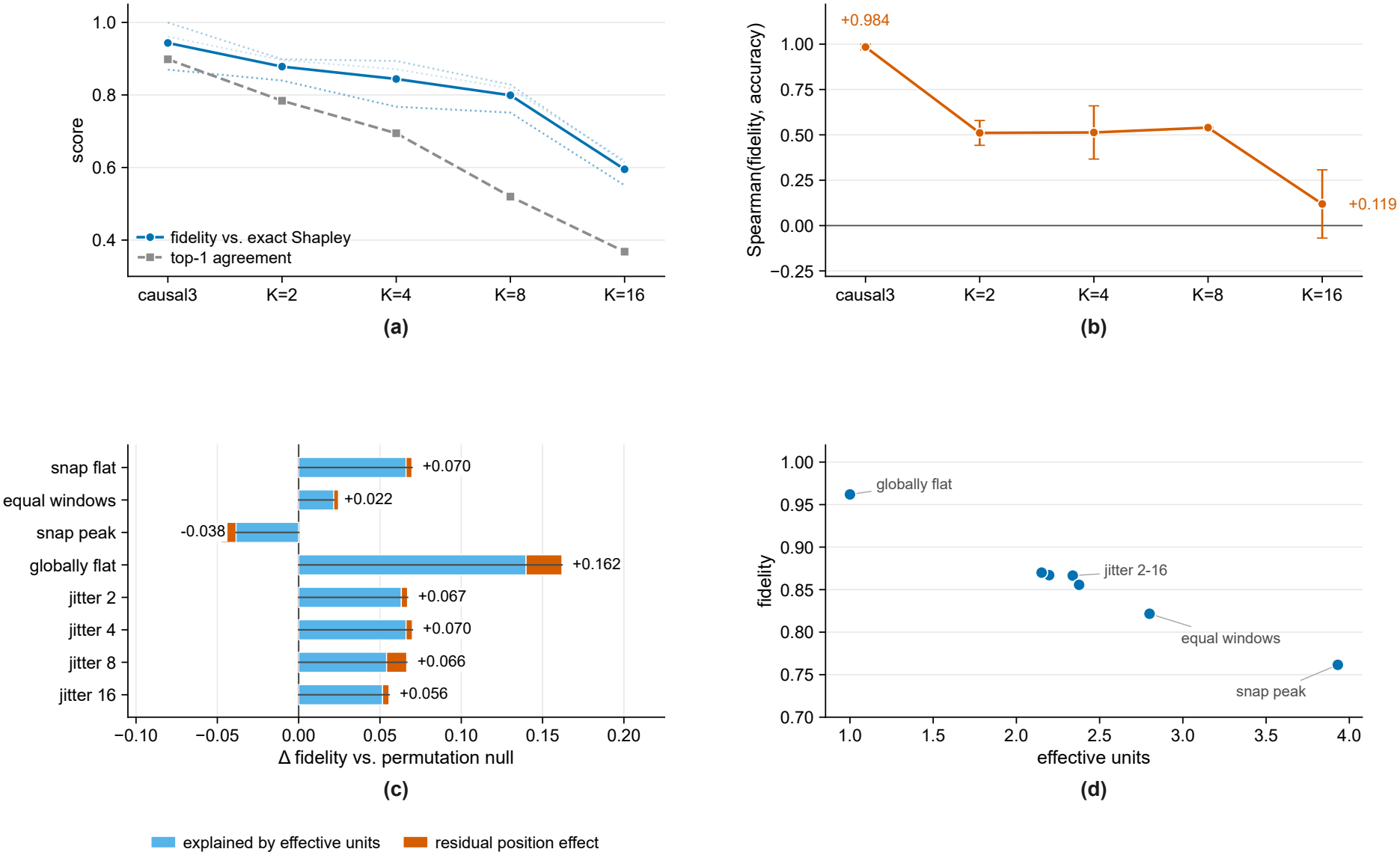
Fidelity follows alignment, and the boundary effect is an artefact of effective units. (a) Mean fidelity against exact Shapley values and mean top-1 agreement along the ladder, with dotted lines for the three model classes separately. (b) Spearman correlation between fidelity and predictive accuracy, mean and standard deviation over three seeds, from 0.984 at the aligned partition to 0.119 at sixteen windows. (c) Change in fidelity against the length-matched permutation null at K = 8, split into the part explained by effective units and the residual position effect, with the thin line giving the total. (d) Fidelity against effective unit count for the same nine rules.

### Boundary placement is an artefact of effective units

Fidelity is a function of the attributions, so a partition that concentrates attribution mass on a few units scores higher for reasons unrelated to where its boundaries lie. To separate the two we fix K = 8 and vary only the cut positions, comparing nine rules against a length-matched permutation null (Table 3).

**Table 3.** Boundary rules at a fixed unit count of eight. The fidelity gain is decomposed into the change in effective units and the residual position effect.

| rule | fidelity | eff. units | Δ fidelity vs null | explained by eff. | residual | 95% CI of residual |
|---|---|---|---|---|---|---|
| snap_flat | 0.870 | 2.15 | +0.070 | +0.066 | +0.004 | [-0.014, +0.017] |
| equal | 0.822 | 2.80 | +0.022 | +0.024 | -0.003 | [-0.022, +0.013] |
| snap_peak | 0.762 | 3.93 | -0.038 | -0.048 | +0.009 | [-0.012, +0.030] |
| glob_flat | 0.962 | 1.00 | +0.162 | +0.140 | +0.022 | [-0.007, +0.046] |
| jit2 | 0.867 | 2.20 | +0.067 | +0.063 | +0.004 | [-0.013, +0.018] |
| jit4 | 0.870 | 2.15 | +0.070 | +0.066 | +0.004 | [-0.013, +0.018] |
| jit8 | 0.867 | 2.34 | +0.066 | +0.054 | +0.012 | [-0.002, +0.025] |
| jit16 | 0.856 | 2.38 | +0.056 | +0.052 | +0.004 | [-0.012, +0.018] |
| shuf (null) | 0.800 | 3.18 | 0.000 | 0.000 | 0.000 | [0.000, 0.000] |

Moving the cuts raises mean fidelity by 0.070 over the null. Of that, 0.066 comes from the change in the effective number of units, the participation ratio of attribution mass, leaving 0.004 (95% CI [−0.014, +0.017]) as a pure position effect. At this granularity the placement of a boundary is not detectable. The rule that scores best does so because it makes the attribution look concentrated, which is what the metric rewards.

The residual is not zero in general, and its dependence on granularity is informative. Repeating the decomposition along the ladder gives +0.049, +0.043, +0.023 and +0.004 at K = 2, 3, 4 and 8. Pooled over K = 2 to 8 the estimator returns +0.051 total, +0.032 explained and +0.019 residual (CI [0.011, 0.027]). A cut matters in proportion to how much structure it can move, half the waveform with two units and a thirty-second of it with eight.

Two rules make the artefact visible on their own (Fig. 2c,d). The globally flat rule reports a fidelity of 0.962 with an effective unit count of 1.00, a degenerate partition, whose 0.162 gain over the null is 0.140 explained by effective units alone. Peak snapping lowers fidelity by 0.038, explained by its increase in effective units. Moving every cut by *δ* leaves fidelity within noise up to *δ* = 8 samples and degrades beyond it, with the residual position effect between 0.004 and 0.012. Exact placement is unnecessary, but a position effect below 0.02 is indistinguishable from the null.

### A label-free criterion has narrow, measurable scope

Label-free criteria are the only ones available without a ground truth, so their scope has to be measured rather than assumed. The four we test are bootstrap ensemble dispersion at the mixture points, distance from a parametric manifold, distance from a learned manifold, and cross-class disagreement.

On the benchmark, ensemble dispersion tracks fidelity at −0.724 and manifold distance at −0.673. Prediction accuracy tracks it at +0.468, with the wrong sign. The dispersion number is a statement about ranking partitions, not models. Pooled over the ladder the correlation is −0.76, but within a fixed partition it falls to |*ρ*| ≤ 0.63 and can vanish (+0.01 at K = 2). A criterion that separates partitions and not models is still useful before a partition is chosen, but it cannot pick the better model under a fixed partition.

On the simulated sites the ordering survives and the manifold criterion splits by target. It predicts which unit matters most (pooled *ρ* = −0.454, 3 of 4 channels, permutation p < 0.001, leave-one-channel-out worst −0.385) but never the full profile. All eight proxies fail, and the pooled −0.75 that a naive analysis returns for the parametric proxy is a cross-channel artefact. Within channels the same proxy ranges from −0.72 to +0.30, and pooling hides the sign flip.

A stronger manifold model does not widen the scope. A 0.64M-parameter U-Net *β*-VAE and a diffusion model both leave it unchanged, because the waveforms already lie in a 30-dimensional linear subspace (held-out PCA residual 2.1 × 10^−4^ to 1.43 × 10^−3^) and the denoiser’s noise floor (0.027 to 0.033) is the same order as the seam it is meant to detect (Methods). Replacing hard boundaries with 6-sample ramps raises manifold distance by 55% while fidelity moves by 0.0197 in profile and +0.0046 in top-1. Distance is a relative ordering within a fixed construction, not a sufficient statistic.

### Direction can only be tested along the full attributed vector

A second intervention asks whether attribution direction survives a non-additive model. As units we take the 37 morphological quantities that standard pulse-wave analysis extracts, with permutation Shapley values for the GBM. For an additive model the agreement would be a tautology, which is why the non-additive class is required. Shifting every feature along its own attribution sign by *δ* = 0.03 standard deviations moves the prediction in the attributed direction on 0.605 of test samples on the radial channel (95% CI [0.570, 0.640], sign-permuted control 0.511), and on 0.673 of the photoplethysmographic channel (CI [0.639, 0.704], control 0.537). The brachial channel is intermediate at 0.524 [0.492, 0.559]. The carotid channel reverses, at 0.490 [0.455, 0.529], with consistency falling as the dose grows, a slope of −1.000 where the other three give +1.000.

Two artefact explanations are ruled out. The reversal is not estimation noise. Independent permutation estimates agree on signs most often here (0.934 on large attributions against 0.856 to 0.906 elsewhere), and quadrupling the count changes nothing (0.488 against 0.490). Nor is it small. The mean prediction change at *δ* = 0.03 is 0.066, the same order as elsewhere (0.068 to 0.078). What remains is a property of the channel we do not explain, where the attributed direction is anti-aligned with the model’s response. The dose matters both ways. At |*δ* | = 0.01 consistency falls below chance everywhere (0.370 to 0.441), so a direction test is meaningful only above the model’s threshold spacing, and single-feature interventions pass on none of 32 trials. Direction can only be tested along the full attributed vector. The unit of intervention, like the unit of attribution, is a partition rather than a piece of one.

### The criteria already in use disagree, and the most common sanity check is saturated

On the same 80 partitions, deletion AUC and KAR at k = 1 correlate at −0.64 within channels although both are defined so that higher is better. One rewards concentration on units whose removal changes the output, the other units that suffice after retraining, and at eight units these oppose. ROAR and KAR at k = 4 have no dynamic range at all. Retraining recovers the output regardless of which units are kept. Model randomization, the most common sanity check, takes values between 0.984 and 1.000 on every partition and cannot discriminate. KAR at k = 1 is the only external criterion with a stable within-channel sign (*ρ* = +0.24 to +0.46), at the cost of labels and four retrainings. The geometric criterion agrees with it (*ρ* = −0.40) at no retraining cost.

A reliability ceiling sits under all of these comparisons. Split-half reliability of the two fidelity targets is 0.983 for the profile correlation and 0.929 for top-1 agreement, capping the |*ρ*| any comparison between partitions can reach at 0.99 and 0.96. An indicator with reliability below roughly 0.5 cannot support a claim that one method beats another however many partitions are averaged. Averaging shrinks the standard error, not the ceiling. At 0.983 and 0.929 the targets are reliable enough that the failures reported here cannot be blamed on a noisy target.

Saturation is not specific to these sites. Two independent arterial-pressure datasets, VitalDB (2,052 intraoperative waveforms, 98 cases) and MIMIC-BP (12,750 intensive-care waveforms, 425 patients), were run through the same pipeline. Randomization stayed between 0.970 and 0.998 on all 200 seed-partition cells. The check rejects nothing on any of the three datasets. Disagreement, by contrast, does not transfer as a magnitude. Ten settings differing only in dataset, readout target and min-max normalization span a deletion-to-KAR correlation from +0.199 to −0.688. Within VitalDB, flipping that one flag moves KAR at k = 1 from 0.079 to 0.551 and the correlation from −0.179 to −0.606 in all three seeds. No single scalar orders them. The readout without amplitude information opposes most strongly (−0.688), MIMIC-BP reaches −0.208, and pulse pressure gives 0.582. The sign is negative in nine of ten. The magnitude belongs to the setting. Saturation transfers.

Human pulse waves give the same two readings without a generator. A 57-subject cohort contributes 334 cycles from a 25-element array. Diastolic pressure is its readout, the only one of five candidates that generalises to held-out subjects (Methods). Randomization rejects nothing either, between 0.990 and 1.000 over 120 split-partition cells. At a fixed count of eight, moving only the boundaries reshapes the map. The time-resolved profile correlates at 0.68 against equal windows and 0.64 against jittered ones, the peak attribution shifts by 18 of 256 samples, and 56% of the top quartile is shared (Fig. 3e). Criterion disagreement appears here too, but its sign is unstable, so we do not claim it.

**Fig 3.**
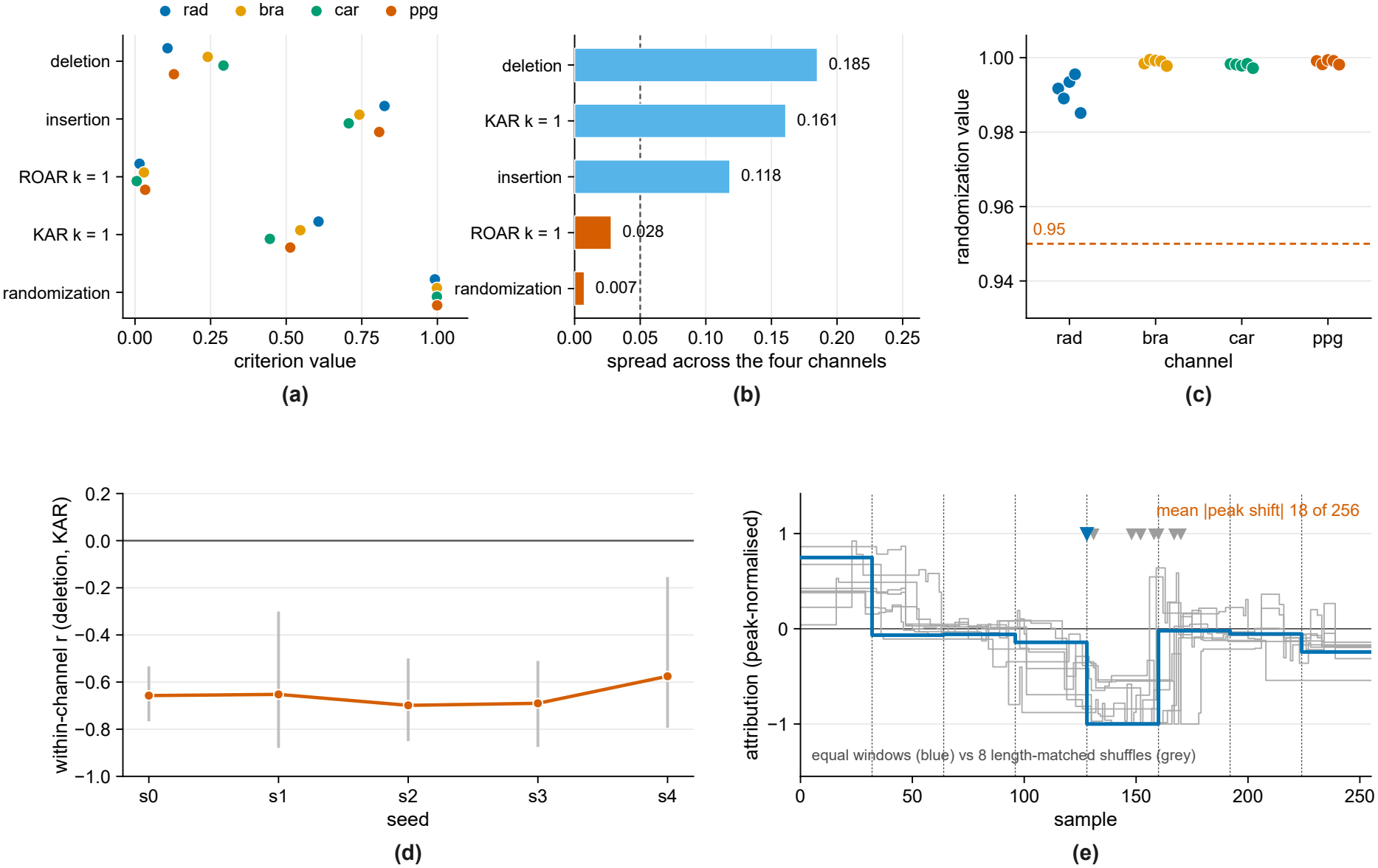
Criteria separate on some sites, saturate on all of them, and are stable across seeds. (a) Mean criterion value on the four PWDB arterial sites. (b) Spread across sites, with almost none for randomization and for ROAR at k = 1. (c) Randomization against partition for the four sites and five seeds, where the check meant to reject a broken explanation rejects nothing. (d) Within-channel correlation of deletion AUC with KAR at k = 1 for five seeds. (e) Time-resolved attribution on the 57-subject human cohort at a fixed count of eight, one curve per boundary placement, equal windows in blue and eight length-matched shuffles in grey, each scaled to its own peak. Triangles mark the peak of each curve. The unit count and the model are unchanged across curves.

None of these readings depends on the seed. Five seeds changing the split, the background samples and the initialization left every conclusion intact. Randomization stayed between 0.981 and 1.000 across all 400 seed-channel-partition cells, and deletion AUC and KAR at k = 1 were negatively correlated in all 20 channel-seed combinations (Fig. 3c,d). The aligned-versus-eight-window separation exceeded seed noise, at cross-class agreement 0.913 *±* 0.004 against 0.677 ± 0.008 and top-1 0.735 ± 0.051 against 0.489 ± 0.045. Seed variation moves the numbers, not which partition wins.

### Five numbers to report

All five are cheap, and omitting any one reversed a conclusion.

1. **Effective unit count** (participation ratio of attribution mass). A partition-level fidelity claim without it is confounded with concentration.
2. **Split-half reliability of the fidelity target.** Ours are 0.983 (profile) and 0.929 (top-1). An indicator below roughly 0.5 cannot support comparison between methods. The habit is standard where a measurement is reported^30^ and rare in faithfulness comparisons.
3. **Detector noise floor and dynamic range.** A criterion whose floor is the same order as the effect it measures will report noise as signal.
4. **Both targets, profile and top-1.** On the simulated sites the manifold criterion is valid for one and not the other.
5. **Agreement between at least two independent criteria, with the setting named.** The published criteria disagree on identical partitions, by an amount that depends on dataset, readout and preprocessing. A single criterion is not evidence.

## Discussion

Every claim here is about partitions, not about the physiology behind the waveform. We do not argue that any segment of a tracing carries clinical meaning, nor that attribution maps are useless. We argue that whatever meaning a reader assigns to a highlighted region is only as well-defined as the partition that produced it, and that this can be measured before the map is drawn. The four sites are four instances of the same measurement problem, not four physiological claims.

The practical consequence is a change in what counts as reporting an explanation. A partition is a measurement setting, and it belongs in the methods section next to the sample rate, with the unit count, the rule that placed the boundaries, and the effective number of units the attribution actually used. Two of the five need only one trained model and a validation split, the other three no ground truth. No item requires the explanation method to change.

No ground truth exists for the simulated sites, so nothing there is a fidelity claim. Those results are consistency claims (do model classes agree?) or agreement claims (do two criteria rank partitions the same way?). Their value is independence from the generator, their limit that a criterion can be consistently wrong. The direction result holds on two of four sites, is intermediate on a third and reverses on the fourth, so it is reported as measured heterogeneity rather than as a claim that attribution is causal.

We use exact Shapley values up to K = 8 and permutation sampling at K = 16, validated against exact enumeration at K ≤ 8 (rank correlation ≥ 0.993, fidelity difference ≤ 0.028). No exact enumeration exists at K = 16, so the last rung rests on the estimator below it. We computed the five standard criteria with one architecture (MLP) and one occlusion baseline (the training-set mean waveform), on the same 80 partitions. Other baselines change deletion and insertion systematically. We did not vary it, and the disagreement may not survive that choice.

Two observations would falsify the account. A partition finer than the signal’s kernel that nevertheless yields high fidelity would break the alignment explanation and restore a resolution one. A manifold model whose noise floor is an order of magnitude below the seam it detects, if it then recovered the profile on the simulated sites, would make the criterion’s scope a property of our proxies.

The measured scope is one synthetic benchmark with a known three-parameter generator, four simulated arterial sites, two external pressure datasets and one human cohort, all of them arterial pressure or a function of it. Other signal domains and attribution methods outside the Shapley-style unit family are not covered, and nothing here explains what sets the magnitude of criterion disagreement. Amplitude recoverability and the level of KAR each fail on settings we report. Generality rests on the definitional argument, not on exhaustive measurement, and that argument transfers. Any method that returns a score per unit inherits the partition before it sees the model.

## Methods

### Benchmark generator

Each synthetic waveform is generated from three parameters, a reflection amplitude ratio *r*, a timing offset *d*, and a width *w*, with *d* ≥ 2.6*w* so that the two lobes stay separable. The waveform is 256 samples, and the label is *y* = *g*(*z*(*ϕ* (*x*))) with *ϕ* = (*r, d, w*) z-scored on the training split. Four mechanisms are used. M1 is additive and monotone. M2 adds an *rd* interaction. M3 makes *w* affect the label non-monotonically, as an inverted U. M4 flips the sign of the effect of *r* depending on *d*. The four families are not four datasets. Each is the same generator with a different label function, so a difference between them isolates the label map rather than the input distribution.

Because *ϕ* is defined on any spliced waveform, exact Shapley values are computable for both the true function and any 256-to-1 model, so fidelity is measured against a number rather than against another explanation. All reported Shapley values are exact, over 2^3^ features and 2*^K^* windows. The efficiency identity ∑*_k_ ϕ_k_* = *f* (*x*) − *f* (*x*_bg_) is checked on every evaluation and passed on all 1248 evaluations in this paper.

The width parameter spans 11.5 to 19.2 samples at the generator’s settings, which is what puts a 16-sample window below the scale of a single lobe. That range is chosen so the crossing is observable inside the ladder. It is a property of the benchmark, not a claim about clinical waveforms, whose lobes vary by an order of magnitude more than this.

### Partitions

Three families of partition are compared. In the aligned family the units are the three generative parameters (*r, d, w*), so the partition is computed in feature space and is aligned by construction. It is a ceiling condition rather than a practical proposal. In the fixed-window family the units are *K* equal contiguous blocks of 256*/K* samples, with *K* in {2, 4, 8, 16}, which is what a plotting utility or a fixed patch size produces. The third family moves the boundaries at a fixed *K* = 8, with equal cuts as the reference. The *snap flat* rule places each cut where the second derivative of the waveform magnitude is smallest, and the *snap peak* rule places cuts at local maxima, an adversarial control. *Jitter* moves every cut by a fixed offset to give a dose-response curve, and the *globally flat* rule applies the flatness rule globally rather than per cut, producing an unbalanced partition. A length-matched permutation null closes the set.

Effective unit count is the participation ratio 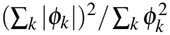 of the attribution mass over units. It equals K when the mass is spread evenly and 1 when one unit carries everything, so it separates how many units were used to build the map from how many units the map actually relies on. Every partition-level fidelity comparison in this paper is reported with it, for the reason given under Excluded mechanisms. The null preserves the unit lengths of the rule being tested and shuffles only their order, which is what makes the residual a position effect rather than a length effect.

### Models, targets, and criteria

Three hypothesis classes are trained on identical splits, ridge regression, gradient boosting, and a two-hidden-layer MLP. Two fidelity targets are reported and never interchanged, **profile correlation** (Pearson correlation over all units and samples) and **top-1 agreement** (does the argmax unit match). The two are not interchangeable and are never pooled. Profile correlation is sensitive to the full vector and is what a fidelity claim is usually about. Top-1 agreement is what a reader of a highlighted segment is actually using, and it can stay high while the profile is wrong. Split-half reliability of each target is estimated by splitting the evaluation set in half, computing the target on both halves and correlating, repeated over draws of the evaluation set.

We evaluate four label-free criteria, bootstrap ensemble dispersion at the Shapley mixture points, distance from a parametric manifold defined by *ϕ*, distance from a learned manifold (PCA, beta-VAE, diffusion), and cross-class disagreement. We also compute five standard faithfulness criteria on the same partitions as external references, deletion AUC, insertion AUC, ROAR at k in 1, 4, KAR at k in 1, 4, and model randomization. These are computed with one architecture (MLP) and one occlusion baseline (the training-set mean waveform). A bootstrap ensemble supplies the dispersion proxy at each mixture point. The proxy is the standard deviation of the criterion across ensemble members, so it needs no labels but does need refitting.

### Arterial sites and statistics

Four sites of the Pulse Wave Database (PWDB)^31^ are used, radial, brachial, carotid and photoplethysmographic, with 3,833 records each, an 80/20 split, and a scalar readout, the absolute systolic pressure, standardized within the training split. Randomness enters through the split, the background samples, the Shapley background draws and the model initialization. The pipeline was repeated under five seeds. Reported values come from seed 0 and the seed-to-seed dispersion is given with the results. No ground truth exists here, so only criteria that do not need one are evaluated, and the synthetic results calibrate what they can be expected to detect. All partitions, models and criteria are evaluated on the same 80 (partition, channel) cells.

Correlations are computed within channel and then averaged, because pooling across channels produces spurious correlations, which we report explicitly. The pooled value for the parametric proxy is the clearest case. It is strong and negative, while the within-channel values change sign. Confidence intervals are percentile bootstrap intervals over test samples, and permutation p values use sign-permuted controls, so a p value is the fraction of sign permutations that give an absolute statistic at least as large as the observed one. The position-effect decomposition is estimated against the length-matched permutation null with bootstrap intervals, repeated at each ladder level.

### Human pulse-wave cohort

The human data are 57 subjects recruited for pulse diagnosis at the First Affiliated Hospital of Guangzhou University of Chinese Medicine. Each subject was recorded at the wrist with a 25-element pressure array at 50 Hz, in three repeats on each side, giving 335 segments of 168 s. The analysis uses the single channel and 12 s window that maximise pulse-band purity times amplitude stability within each segment, after a 0.5 to 10 Hz zero-phase band-pass. Segments failing the amplitude, rhythm, sub-block stability or beat count gates are dropped, and the surviving segments are cut at diastolic feet into foot-aligned median beats of 256 points, min-max normalised per cycle as for PWDB. This leaves 334 cycles from 57 subjects, five to six per subject.

The readout must generalise across subjects, because each subject contributes one cuff measurement and every cycle of that subject carries the same label. Five candidate readouts were screened on six subject-grouped 80/20 splits, with the same architecture as above. Mean held-out R^2^ was +0.20 for diastolic pressure, positive in five of six splits, against −0.26 for systolic pressure (one of six), +0.03 for age (three of six), −0.13 for sex (two of six) and −0.24 for hypertension (one of six). Diastolic pressure is the only readout that generalises, and the one reported. Regressing systolic pressure from a single cycle across unseen subjects does not work at this sample size, which is a limit of the cohort and not of the partition analysis. The five criteria, the 20 partitions and the seed protocol are those used for the arterial sites, with the subject identifier as the grouping variable.

For the profile comparison, each unit attribution is expanded to the 256-sample axis and the resulting step function is compared across boundary placements with a Spearman correlation, the absolute displacement of the peak sample, and the Jaccard overlap of the top quartile of absolute attribution. Each curve in Fig. 3e is the mean over the six splits, normalised to its own peak so that only the position of the attribution is compared.

### External data and readout substitution

Two external arterial-pressure sources are used, with the same partitions, models, occlusion baseline and criteria as the pulse-wave channels. VitalDB^32^ contributes 2,052 intraoperative waveform segments from 98 cases. Each is paired with the monitor’s segment systolic pressure, joined on case identifier rather than row order. The MIMIC-III Waveform Database Matched Subset (MIMIC-BP)^33^ contributes 12,750 intensive-care waveform segments from 425 patients. Its recorded pulse pressure is an exact algebraic function of the waveform envelope, with correlation 1.000000 and zero residual, so it cannot serve as a readout. The MIMIC target is instead the residual of segment mean pressure after linear regression on heart rate and on peak-to-trough amplitude. That residual removes amplitude information and leaves a non-trivial task, with test R^2^ of 0.69, 0.82 and 0.89 for ridge, MLP and gradient boosting. Each source is run with five seeds and 20 partitions per seed.

The readout-substitution experiment holds waveforms, splits and model fixed and changes only the readout. On VitalDB three readouts are available from the same records, the monitor’s systolic pressure, the waveform’s own peak-to-trough amplitude, and an amplitude-free shape energy. Because they come from the same records, a difference between them cannot be a difference between cohorts. Each is run under two preprocessing variants that differ only in whether every waveform is min-max normalized to its own range before fitting. The min-max variant is the one that removes absolute amplitude, and without it the waveform still carries the level information the readout encodes. On the pulse-wave channels four ground-truth readouts, systolic, diastolic and mean pressure and pulse pressure, are substituted at fixed partitions with three seeds. Amplitude recoverability of a readout is the R^2^ of a two-parameter least-squares fit on peak-to-trough amplitude alone. Because the pulse-wave records are stored at unit peak-to-trough range, it is zero for all four of their readouts by construction.

### Direction intervention

The intervention uses the 37 morphological quantities that standard pulse-wave analysis extracts as units, and permutation Shapley values of the gradient boosting model on them. Three design constraints follow from the setup. The model must be non-additive. For an additive model the sum of the attribution changes equals the prediction change identically, so agreement between them carries no information. The dose must exceed the model’s threshold spacing. A boosted tree ensemble responds as a step function, and at |*δ* | = 0.01 standard deviations the response is below the resolving power of the model. The direction must be tested along the full attributed vector. Intervening on single features lets collinear features buffer one another. The reported statistic is the fraction of test samples on which shifting every feature along its attribution sign moves the prediction in the attributed direction, against a sign-permuted control. The control shifts features by the same magnitudes with signs drawn at random and matched on the empirical distribution of signs, so the comparison isolates alignment between attribution and response rather than the size of the shift.

### Excluded mechanisms

Three candidate explanations for the disagreement were tested and rejected. We report them because each is the first thing a reader proposes, and because the rejections are what leaves the result a property of the setting rather than of one measured quantity.

Amplitude recoverability fails as an ordering. The pulse-wave records are stored at unit peak-to-trough range, so peak-to-trough amplitude is 1.000000 for every record and the amplitude fit returns R^2^ = 0.000 for all four ground-truth readouts. The setting with R^2^ = 0.000 is also the one with the strongest disagreement, −0.688. A readout that carries no amplitude information cannot explain why a criterion sensitive to amplitude disagrees.

The level of KAR fails as an ordering. If disagreement tracked how much retraining recovers, the setting with the highest KAR at k = 1 should disagree most. The pulse-pressure readout on these channels has the highest value, 0.582, and among the weakest disagreements, −0.078.

A regression of disagreement on the measured setting descriptors reaches R^2^ of about 0.31, too weak to support a single-scalar account. We report it here rather than in the Results because it is a negative result about an explanation we considered, not a finding.

### Numerical checks

Every reported statistic is regenerated programmatically from a single registry of values, and no number in the text, tables or figures is typed by hand. Each entry records the value, the computation behind it and the input it came from, so a change in any input either propagates to the text or fails the build. The efficiency identity is checked on all 1248 evaluations. The decomposition estimator is checked against a case with a known answer. On the aligned partition the residual is exactly zero by construction, and the estimator returns zero. Exchanging the order of the two decomposition terms does not move the residual beyond its interval. Figure and table values are drawn from the same registry that produces the numbers quoted in the text, so a disagreement between a figure and a sentence is a build failure rather than a typesetting error.

## Data availability

The four arterial sites analysed here are simulated pulse waves rather than measurements. They come from the Pulse Wave Database, a validated one-dimensional cardiovascular model run for 4,374 virtual subjects, which is openly available. Only the single-cycle waveforms that carry all three generative parameters are used, 3,833 per site, and each record is rescaled to unit peak-to-trough range before analysis. Two external sources supply measured pressure. VitalDB contributes 2,052 intraoperative arterial-pressure segments from 98 cases that pass the segment-quality gates, and the MIMIC-III Waveform Database Matched Subset contributes 12,750 intensive-care segments from 425 patients. The 57-subject human cohort cannot be redistributed, because it was collected for clinical pulse diagnosis and the archive carries no consent for open release. Access to de-identified cycles is governed by a data-use agreement issued by the First Affiliated Hospital of Guangzhou University of Chinese Medicine, which reviews each application, and every reported statistic can be recomputed from released derived quantities without the waveforms. The synthetic benchmark, its generative parameters and its evaluation splits are specified in full by the released analysis code.

## Code availability

All code used to produce the figures, tables and statistics in this paper is available at https://github.com/ccartermices/attribution-granularity-fidelity. It covers the partition generators, the exact and sampled Shapley estimators, the fidelity targets, the label-free criteria, the decomposition estimator and the registry that binds every reported number to the computation behind it.

## Acknowledgements

Funding information will be entered in the submission system.

## Ethics

The Pulse Wave Database is simulated. Secondary analyses of VitalDB and the MIMIC-III Waveform Database followed their data-use agreements. The human cohort was approved by the Ethics Review Committee of the First Affiliated Hospital of Guangzhou University of Chinese Medicine (approval JY[2021]146, 25 October 2021), and all subjects gave written informed consent. Waveforms were de-identified before analysis and are reported only in aggregate.

