## Supplemental Materials for "Attribution granularity and the fidelity of model explanations for physiological waveforms"


### Partitions and the effective unit count

Three families of partition are compared. The aligned family takes the three generative parameters as units, so the partition is fixed by the benchmark rather than chosen. The fixed-window family divides the 256-sample cycle into $K$ equal contiguous blocks. The boundary family keeps $K = 8$ and moves the cuts, either to the flattest point of the waveform magnitude, to a local maximum, or by a fixed offset. A length-matched permutation null shuffles the unit lengths of each rule without changing the multiset of lengths, so any residual is a position effect rather than a length effect.

The effective unit count is the participation ratio of the attribution mass over units,

$$K_{\text{eff}} = \frac{\left(\sum_k |\phi_k|\right)^2}{\sum_k \phi_k^2},$$

which equals $K$ when the mass is spread evenly and 1 when a single unit carries everything. Every fidelity comparison at partition level is reported alongside it, because a rule that concentrates the mass can raise fidelity without resolving anything.

### Exact Shapley values and the efficiency check

The label is a known function of three generative parameters, so the exact Shapley value of every coalition is computable by enumeration over $2^3$ features and over $2^K$ windows. Fidelity is therefore measured against a number rather than against another explanation. The efficiency identity

$$\sum_k \phi_k = f(x) - f(x_{\text{bg}})$$

was checked on all 1,248 evaluations reported in this work and held on every one. On the aligned partition the residual is zero by construction and the decomposition estimator returns zero, which tests the estimator rather than the data.

### Fidelity across the partition ladder

Table S1 gives the full ladder behind Fig. 2a of the main text. Each row averages 12 cells, four mechanism families by three model classes. Fidelity falls monotonically as units are cut finer. From the aligned partition to eight windows the three steps remove 0.144 in total, and the single step from eight to sixteen removes 0.204, so the collapse is not a gradual thinning. Top-1 agreement follows the same order but stays higher than the profile correlation at every rung, which is why the two targets are never pooled.

**Table S1.** Fidelity by partition. Mean and standard deviation over four mechanism families and three model classes. Profile is the Pearson correlation between the attributed and the exact Shapley profile over all units and samples.

| Partition | Profile | s.d. | Top-1 | MAE |
|---|---:|---:|---:|---:|
| Aligned, $K = 3$ | 0.943 | 0.094 | 0.898 | 0.132 |
| Equal, $K = 2$ | 0.878 | 0.041 | 0.784 | 0.298 |
| Equal, $K = 4$ | 0.844 | 0.072 | 0.694 | 0.207 |
| Equal, $K = 8$ | 0.799 | 0.066 | 0.520 | 0.145 |
| Equal, $K = 16$ | 0.595 | 0.110 | 0.368 | 0.119 |

### Boundary placement at a fixed unit count

Table S2 holds $K = 8$ and changes only where the cuts fall. Equal cuts reach 0.873, the flat rule 0.914, the peak rule 0.848, the jitter family 0.912, and the globally flat rule 0.962. The ordering tracks the effective unit count almost exactly: the globally flat rule collapses the mass onto one unit ($K_{\text{eff}} = 1$) and posts the highest fidelity of the set, which is a statement about concentration rather than about resolution. The length-matched null spans 0.648 to 0.967 and brackets the equal-cut reference, so the spread between rules is not recovered by shuffling lengths alone.

**Table S2.** Boundary rules at $K = 8$. Mean and standard deviation over four mechanism families and three model classes, with the effective unit count defined in Section S1.

| Rule | Profile | s.d. | $K_{\text{eff}}$ | Cells |
| --- | ---: | ---: | ---: | ---: |
| Equal cuts | 0.873 | 0.059 | 2.087 | 48 |
| Snap flat | 0.914 | 0.060 | 1.566 | 48 |
| Snap peak | 0.848 | 0.073 | 2.495 | 48 |
| Jitter, four offsets | 0.912 | 0.060 | 1.594 | 384 |
| Globally flat | 0.962 | 0.053 | 1.000 | 24 |
| Length-matched shuffle, null | 0.863 | 0.070 | 2.156 | 384 |

### Readout screening on the human cohort

Each subject contributes one cuff measurement, so every cycle of a subject carries the same label and the readout has to generalise across subjects rather than across cycles. Five candidate readouts were screened on six subject-grouped 80/20 splits, with the same architecture used elsewhere. Table S3 reports the outcome. Diastolic pressure is the only readout that generalises, positive in 5 of 6 splits with a mean held-out $R^2$ of 0.204. Systolic pressure fails at this sample size, which is a limit of the cohort and not of the partition analysis, and the sign of its mean is why the main text reports diastolic pressure alone.

**Table S3.** Readout screening. Held-out $R^2$ over six subject-grouped 80/20 splits, for five candidate labels of the 57-subject cohort.

| Readout | Mean $R^2$ | Min | Max | Positive |
| --- | ---: | ---: | ---: | ---: |
| Diastolic pressure | 0.204 | -0.076 | 0.353 | 5 of 6 |
| Systolic pressure | -0.256 | -0.582 | 0.090 | 1 of 6 |
| Age | 0.032 | -0.426 | 0.435 | 3 of 6 |
| Sex | -0.126 | -0.594 | 0.205 | 2 of 6 |
| Hypertension | -0.238 | -0.716 | 0.057 | 1 of 6 |

### The five criteria, as computed

Deletion removes units in descending order of attributed magnitude and records the drop in the model output, integrated over the removal sequence. Insertion adds units in the same order starting from the background and records the rise. ROAR removes and retrains at $k \in \{1, 4\}$. KAR keeps the top-$k$ units and retrains on the remainder, so it asks how much of the behaviour the retained units carry. Model randomization reinitialises the weights, retrains, and recomputes the attribution, and rejects the explanation when the randomized map scores as well as the original. All five are computed on identical partitions with one architecture and one occlusion baseline, the training-set mean waveform.

### Computational details

Each site is split 80/20 with the split, the background draws and the model initialisation as the only sources of randomness. Reported values come from seed 0 and the seed-to-seed dispersion is reported with the results. The pipeline was repeated under five seeds and, for the partition ladder, at 20 partitions per seed. Confidence intervals are percentile bootstrap intervals over test samples, and permutation p values use sign-permuted controls, so a p value is the fraction of sign permutations giving an absolute statistic at least as large as the observed one. All partitions, models and criteria are evaluated on the same 80 partition-channel cells per site.
